# Molecular and Phenotypic Deficits in Down Syndrome Enamel

**DOI:** 10.64898/2026.12.15.774025

**Authors:** G.H.S. Bomfim, G-Y Son, E. Mitaishvili, K. Rosenberg, E. Budjab, F.V. Ramirez Rozzi, B. Hu, H. Erdjument-Bromage, K Schade, J.M. Espinosa, K.D. Sullivan, S. Habelitz, B. Rothermel, Y. Idaghdour, T.G. Bromage, R.S Lacruz

**Author notes:** both authors contributed equally to this work (G.H.S. Bomfim, G-Y Son).

## Abstract

Down syndrome (DS), which is caused by trisomy of human chromosome 21, is associated with multiple phenotypes, including intellectual disability, craniofacial abnormalities, immune dysfunction and diverse developmental delays. Individuals with DS also exhibit oral abnormalities affecting the dentition, although the molecular basis of these defects remains poorly understood. We characterized the enamel phenotype, calcium signaling, and transcriptomic profiles of ameloblasts—the enamel-forming cells—in Dp16 mice, a mouse model of DS. Although the dentition developed normally, Dp16 mice exhibited reduced enamel calcium content, altered enamel mechanical properties. Incisor crowns were shorter consistent with increased tooth wear. Live-cell calcium imaging revealed reduced calcium signaling in Dp16 ameloblasts, including decreased store-operated calcium entry (SOCE) and mitochondrial calcium responses. Transcriptomic analysis of ameloblasts identified a downregulation of genes involved in the early stages of tooth formation and increased expression of genes involved in enamel matrix formation. Pathway analysis showed a downregulation of functions associated with mitochondria. Together, these findings provide a molecular framework for understanding enamel abnormalities in individuals with DS.

## Introduction

Down syndrome (DS), also known as trisomy 21, is one of the most common chromosomal abnormalities, occurring in approximately 1 in 700 births. It is caused by the presence of an extra copy of human chromosome 21 (Hsa21)^1,2^. DS is one of the most common genetic causes of intellectual disability and is associated with several other health conditions, including Alzheimer’s disease, motor disorders, and congenital heart disease ^3^. Multiple genes and genetic loci on Hsa21 contribute to the complex pathogenesis of DS^3^. Hsa21 contains more than 200 protein-coding genes¹. In addition to these well-known health concerns, individuals with DS experience several oral deficits, including tooth defects, hyposalivation, and a high prevalence of periodontal disease, all of which can severely affect the quality of life^4–7^ ^8^. Enamel defects in individuals with DS include malformed teeth, thinner enamel (hypoplasia) and mineralization defects^9–12^. The molecular mechanisms underlying these enamel defects remain unknown but likely to involve developmental processes during tooth formation.

The formation and mineralization of dental enamel are complex processes, and variants in numerous genes involved can cause abnormal enamel phenotypes^13,14^. Ameloblasts are the cells responsible for enamel formation during a secretory phase and its mineralization during the maturation stage. During the secretory stage they express a unique set of proteins, including amelogenin, enamelin, ameloblastin, and others^13,15^. These enamel matrix proteins provide the foundation for the initial growth of hydroxyapatite crystals in highly organized patterns, conferring unique biomechanical properties to enamel^13,16^. These are characterized by the organization of enamel prisms or rods, and interrod enamel, into specific patterns^17^. Once enamel formation is complete, maturation stage ameloblasts switch gene expression toward the removal of the matrix and increasing mineral transport to support crystal growth expansion^18^. Fully mineralized enamel is a calcium (Ca²⁺)-rich biomaterial^19,20^. At the cellular level, numerous Ca²⁺-associated proteins regulate Ca²⁺ influx and extrusion during hydroxyapatite crystal mineralization^14,19^. Among these proteins, ameloblast Ca²⁺ influx is largely controlled by the highly Ca²⁺-selective ORAI1 channel, which is activated by the STIM1 and STIM2 proteins through a system known as store-operated Ca²⁺ entry (SOCE)^21,22^. Pathogenic variants in enamel-specific genes or essential genes involved in Ca²⁺ homeostasis can result in enamel hypomineralization^14^, compromising the functional integrity of the tooth and potentially increasing susceptibility to dental caries^13^.

DS is also associated with altered energy metabolism, including reduced energy production, mitochondrial defects, and increased oxidative stress^23–27^. In ameloblasts, mitochondria play an important role in supporting Ca²⁺ signaling and increasing oxidative phosphorylation and ATP production during the enamel mineralization stage^28,29^ and mitochondrial disorders have been associated with enamel hypomineralization^30^.

Research on DS has been greatly advanced by the development of animal models, which have improved our understanding of the consequences of gene triplication by establishing genotype-phenotype relationships and, importantly, uncovering the contributions of dosage-sensitive genes to DS pathophysiology^1,31,32^. One of the most widely used DS mouse models is Dp16 [*Dp(16)1Yey*], which exhibits many features of DS^33–37^. This model carries three copies of most genes orthologous to human chromosome 21 that are located on the long arm of Hsa16 and does not triplicate genes that are not present on Hsa21^34^.

We recently reported that Dp16 mice exhibit hyposalivation, similar to individuals with DS^38^. We demonstrated that hyposalivation in this DS mouse model is associated with deficient SOCE in salivary glands^38^. Because SOCE is a major contributor to Ca²⁺ influx in ameloblasts and individuals with DS may exhibit enamel hypomineralization, we characterized their enamel phenotype and investigated whether Ca²⁺ signaling is also impaired in ameloblasts from Dp16 mice and characterized their enamel phenotype. We showed that ameloblasts from Dp16 mice exhibit several Ca²⁺ signaling defects, including decreased SOCE. The enamel of Dp16 mice was deficient in calcium content and exhibited impaired biomechanical properties. Transcriptomic analysis of Dp16 ameloblasts revealed increased levels of several enamel matrix proteins and decreased expression of mitochondrial-associated genes. Together, these findings provide evidence that tooth defects in DS may result, at least in part, from impaired Ca²⁺ signaling required for proper enamel mineralization.

## Results

### Altered enamel phenotype of Dp16 mice

To characterize the enamel phenotype of Dp16 mice, we first analyzed the incisors by scanning electron microscopy (SEM). Cross-sections of the lower incisors from WT and Dp16 mice were examined by SEM in secondary electron mode after acid etching to investigate the rod-interrod pattern. Acid etching reveals aspects of enamel microstructure and can help identify differences in its organization, as previously reported^21^. Dp16 mice exhibited apparently normal enamel rod–interrod patterns, suggesting that the overall organization of enamel during the secretory stage was preserved (Figs. 1a, b). However, the enamel of Dp16 mice showed less clearly defined boundaries between rods and interrod regions, raising the possibility of altered matrix organization or protein retention within the mineralized tissue (Fig. S1). In addition, the outermost enamel layer of Dp16 incisors appeared thinner than in WT incisors (Fig. 1 a,b and S1).

**Fig. 1.**
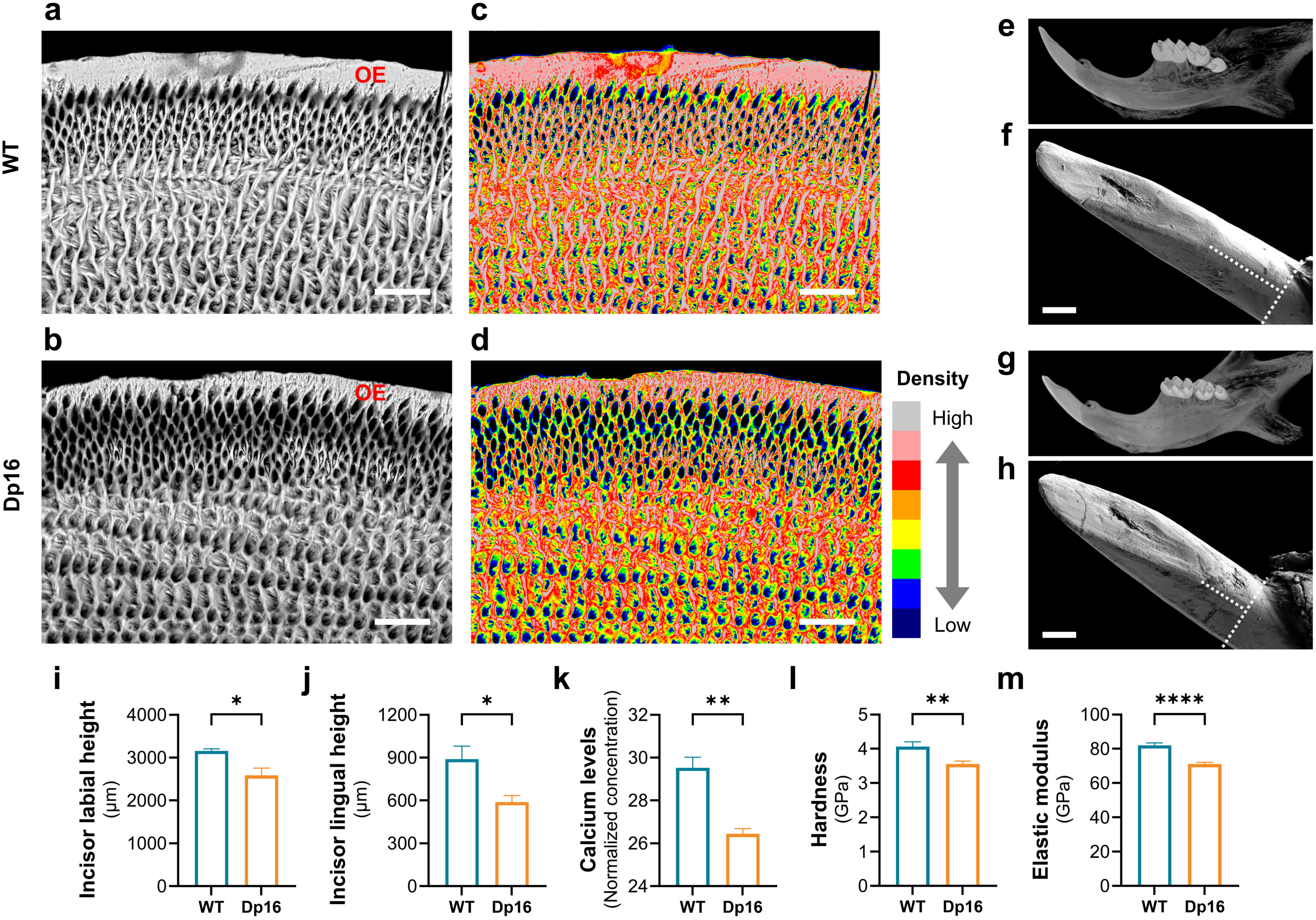
Altered enamel structure, mineralization, and mechanical properties in Dp16 mice. **a, b** Representative secondary electron SEM micrographs of the incisor enamel microstructure in WT (**a**) and Dp16 (**b**) mice. Scale bars = 10 μm. OE, outermost enamel layer. **c, d** Representative BSE-SEM micrographs of incisor enamel from WT (**c**) and Dp16 (**d**) mice. The color scale of color-coded density maps indicates relative mineralization from low (dark blue) to high (gray). Scale bars = 10 μm. **e-h** Representative micro-CT images of the mandibles (**e**, **g**) and SEM images of mandibular incisors (**f**, **h**) from WT and Dp16 mice. White dashed lines indicate the lingual crown height of the incisor. Scale bars = 200 μm. **i**, **j** Quantification of labial (**i**) and lingual (**j**) crown height of the incisor. **k** Quantification of calcium levels in incisor enamel by EDX in WT and Dp16 mice. **k, l** Quantification of enamel hardness (**k**) and elastic modulus (**l**) in WT and Dp16 mice. *n* = 4 mice per group. Data are presented as the mean ± SEM from at least three independent experiments. Statistical significance was determined using a two-tailed unpaired Student’s *t*-test. (* *P* < 0.05, ** *P* < 0.01, **** *P* < 0.0001).

To compare enamel mineralization, we performed backscattered electron imaging by BSE-SEM. In this imaging mode, regions containing elements with higher atomic numbers generally produce a brighter signal, whereas regions with lower average atomic numbers appear darker. Because dental enamel is composed primarily of hydroxyapatite crystals, which contain abundant calcium and phosphate^13^, differences in BSE-SEM signal can provide a relative indication of mineralization^21^. Enamel cross-sections from Dp16 mice appeared slightly darker than those from WT controls (Figs. 1a, b) as confirmed by color coded images subjected to an 8-bit color look-up table for visual comparison of differences in mineralization density between samples, consistent with reduced mineralization (Figs.1c, d). Reduced mineralization could increase susceptibility to tooth wear. To investigate this possibility, we examined the jaws by micro-computed tomography (micro-CT) and SEM. We found no evidence of impaired tooth eruption or tooth agenesis in Dp16 mice (Figs. 1e, g, and S2). However, incisor crown height was significantly shorter in Dp16 mice than in age- and sex-matched WT controls (Figs. 1f, h, i, j, and S3), a finding consistent with increased tooth wear.

To further characterize differences in mineralization, we assessed the elemental composition of incisor enamel using energy-dispersive X-ray spectroscopy (EDX/EDAX). Enamel from Dp16 mice showed an approximately 10% reduction in elemental calcium compared with WT controls (Fig. 1k). Because mineral content can influence the mechanical properties of enamel, we next performed nanoindentation analysis on incisors from Dp16 and age-matched WT mice. Enamel from Dp16 mice exhibited reduced hardness (Fig. 1l) and elastic modulus (Fig. 1m), indicating impaired mechanical properties. Together, these findings show that Dp16 enamel has reduced mineralization and calcium content, together with lower hardness and elastic modulus. These changes may increase its susceptibility to wear.

### Deficient Ca²⁺ signaling in Dp16 ameloblasts

Because Dp16 enamel showed reduced calcium content, we next investigated whether SOCE was altered in the enamel forming ameloblasts. We isolated ameloblasts from the lower incisors of Dp16 and WT mice, as previously described ^21^. Cells were loaded with the cytosolic Ca^2+^ indicator Fura-2 AM and perfused with cyclopiazonic acid (CPA), a sarco/endoplasmic reticulum Ca^2+^-ATPase (SERCA) inhibitor. External Ca^2+^ was then reintroduced to stimulate SOCE in the presence or absence of the ORAI1 inhibitor synta-66, as previously reported^39–41^. SOCE peak was approximately 30% reduced in cultured ameloblasts from Dp16 mice compared with WT cells (Figs. 2a–b) and the flux of Ca^2+^ was slower (Fing. 2c). Treatment with synta-66 further reduced Ca^2+^ entry in both genotypes, as expected, supporting the involvement of ORAI channels in this response (Figs. 2a–b).

**Fig 2.**
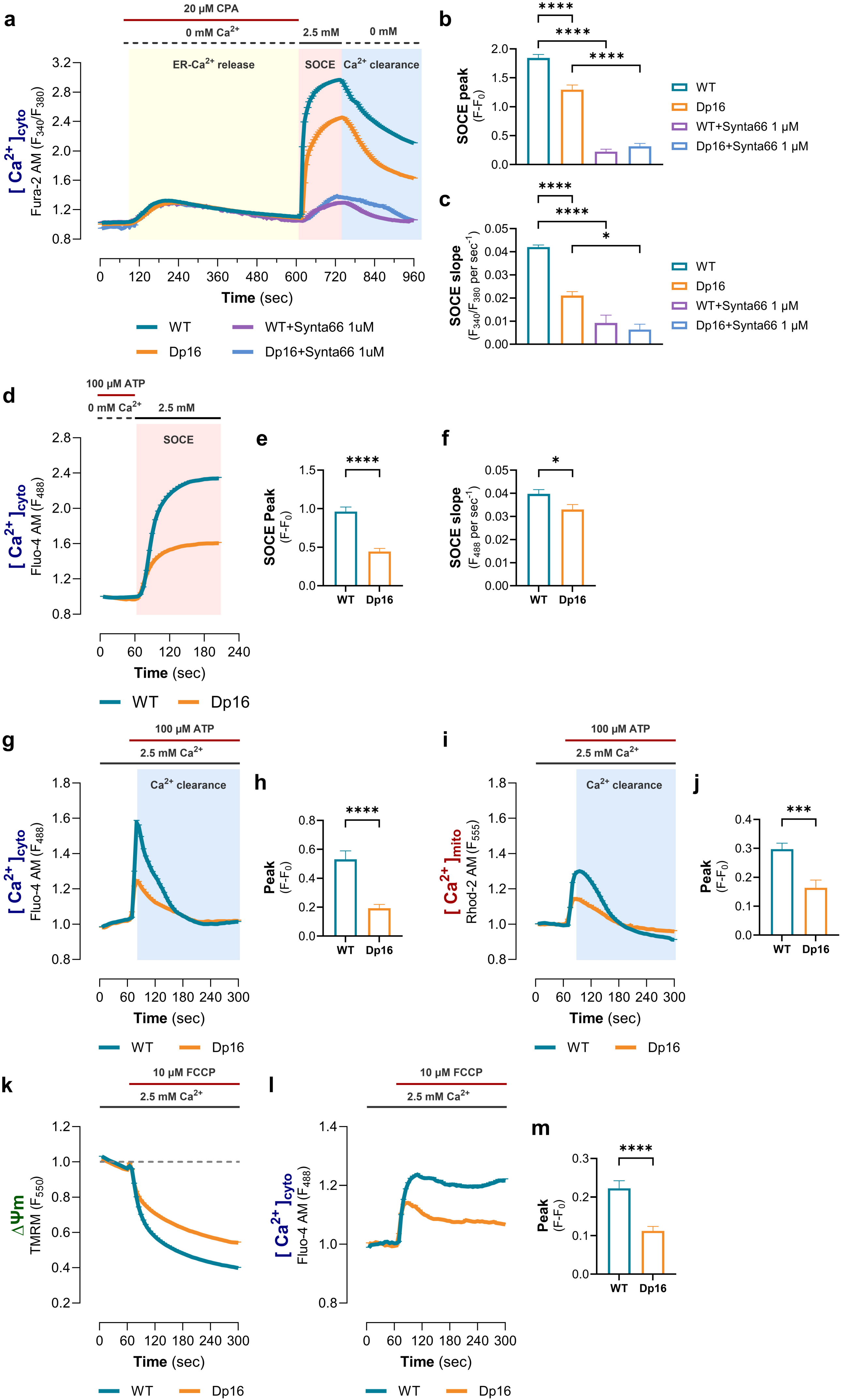
Impaired SOCE and mitochondrial Ca^2+^ uptake in Dp16 ameloblasts. **a-c** Cytosolic Ca^2+^ responses measured using Fura-2 AM (**a**) and quantification of SOCE peak amplitude (**b**) and slope (**c**) in WT and Dp16 ameloblasts in the presence or absence of the ORAI channel inhibitor syntax-66 (1 µM). **d-f** ATP-induced SOCE in Fluo-4 AM loaded cells (**d**) and quantification of SOCE peak amplitude (**e**) and slope (**f**) in WT and Dp16 ameloblasts. **g-j** Simultaneous cytosolic Ca^2+^ responses measured using Fluo-4 AM (**g**) and mitochondrial Ca^2+^ responses measured using Rhod-2 AM (**i**), and quantification of their respective peak amplitudes (**h**, **j**) following stimulation with 100 µM ATP in the presence of 2.5 mM extracellular Ca^2+^ in WT and Dp16 ameloblasts. **k-m** Mitochondrial membrane potential (ΔΨm) measured using TMRM (**k**), cytosolic Ca^2+^ responses measured using Fluo-4 AM (**l**), and quantification of peak amplitude (**m**) following treatment with 10 µM FCCP in the presence of 2.5 mM extracellular Ca^2+^ in WT and Dp16 ameloblasts. *n* = 6 mice per group. Data are presented as the mean ± SEM from at least three independent experiments. Statistical significance was determined using one-way ANOVA followed by Tukey’s multiple comparisons test (**b**, **c**) or a two-tailed unpaired Student’s *t*-test (**e**, **f**, **h**, **j**, **l, m**). (** *P* < 0.05, ** *P* < 0.01, *** *P* < 0.001, **** *P* < 0.0001).

Because CPA passively depletes ER Ca^2+^ stores without directly activating inositol 1,4,5-trisphosphate receptors (IP_3_Rs), the major ER Ca²⁺ release channels involved in activating SOCE in ameloblasts^39,41^, we next asked whether IP_3_R-mediated stimulation elicited similar responses in Dp16 and WT ameloblasts. Ameloblasts were loaded with Fluo-4 AM and incubated in calcium-free external solution before stimulation with adenosine triphosphate (ATP), which activates purinergic signaling and induces IP3-mediated ER Ca^2+^ release. Ca^2+^ was then reintroduced into the solution to stimulate SOCE. The cytosolic Ca^2+^ peak was approximately 50% lower in Dp16 cells (Figs. 2d–f). Together, these findings indicate that SOCE is reduced in Dp16 ameloblasts, including when ER Ca^2+^ release is stimulated through purinergic signaling.

ORAI1 channel activation can also influence mitochondrial Ca^2+^ uptake ^42,43^. In ameloblasts, SOCE promotes mitochondrial Ca^2+^ uptake through the mitochondrial calcium uniporter (MCU)^29^. Because mitochondrial Ca^2+^ is important for ATP production and overall mitochondrial function, we next investigated whether SOCE-dependent mitochondrial Ca^2+^ uptake was altered in Dp16 ameloblasts. We loaded Dp16 and WT ameloblasts with the cytosolic and mitochondrial Ca^2+^ indicators Fluo-4 AM and Rhod-2 AM, respectively, and simultaneously recorded Ca^2+^ transients in response to ATP stimulation. Both cytosolic (Figs. 2 g, h) and mitochondrial (Figs. 2 i, j) Ca^2+^ responses were reduced in Dp16 ameloblasts. This reduction does not necessarily indicate an intrinsic defect in MCU function; it may instead reflect diminished mitochondrial Ca^2+^ uptake secondary to reduced Ca^2+^ entry through SOCE. We next asked if the Ca^2+^ pools in the mitochondria were also altered. Ameloblasts were loaded with TMRM (tetramethylrhodamine methyl ester), a cell-permeant fluorescent dye used to monitor mitochondrial membrane potential (ΔΨm), and then treated with FCCP, a protonophore that dissipates the mitochondrial membrane potential. FCCP treatment decreased TMRM fluorescence, as expected (Fig. 2k), and elicited a reduced cytosolic Ca^2+^ signal in Dp16 ameloblasts compared to WT cells (Figs. 2 l, m). This smaller FCCP-evoked signal is consistent with a reduced releasable mitochondrial Ca^2+^ pool. These findings support an association between impaired SOCE and altered mitochondrial calcium handling in Dp16 ameloblasts.

### Transcriptome analysis shows enrichment in enamel genes and decreased mitochondrial function

To obtain a broader view of gene-expression changes and identify potential alterations in pathways involved in Ca^2+^ signaling in Dp16 ameloblasts, we performed bulk RNA sequencing (RNA-seq). A total of 5,874 genes (2,933 upregulated and 2,941 downregulated) were differentially expressed in Dp16 compared with WT ameloblasts (Benjamini–Hochberg-adjusted P < 0.01; Figs. 3a and S4). Selected Hsa21 orthologs triplicated in Dp16 mice showed higher transcript levels in Dp16 ameloblasts than in WT cells. These genes included *Dyrk1a*, *Rcan1*, *Sod1*, and three interferon receptors (*Ifngr2*, *Ifnar2*, and *Ifnar1*), consistent with the expected gene-dosage effects associated with trisomy 21 (Fig. 3b). We next examined genes involved in enamel matrix formation. *Amelx*, *Enam*, and *Mmp20* were significantly upregulated in Dp16 ameloblasts. *Ambn* expression was also elevated and almost reached significance (adjusted P = 0.014; Fig. 3c). These four genes are highly expressed in the secretory stage, and pathogenic variants are known to cause enamel defects. Other genes associated with enamel deficiencies, including *Fam83h*^44^*, Wdr72*^45^, and *Grp68*^46^, were significantly downregulated (Fig. 3c), with *Grp78* and *Wdr72* being highly expressed in the maturation stage^13^.

**Fig. 3.**
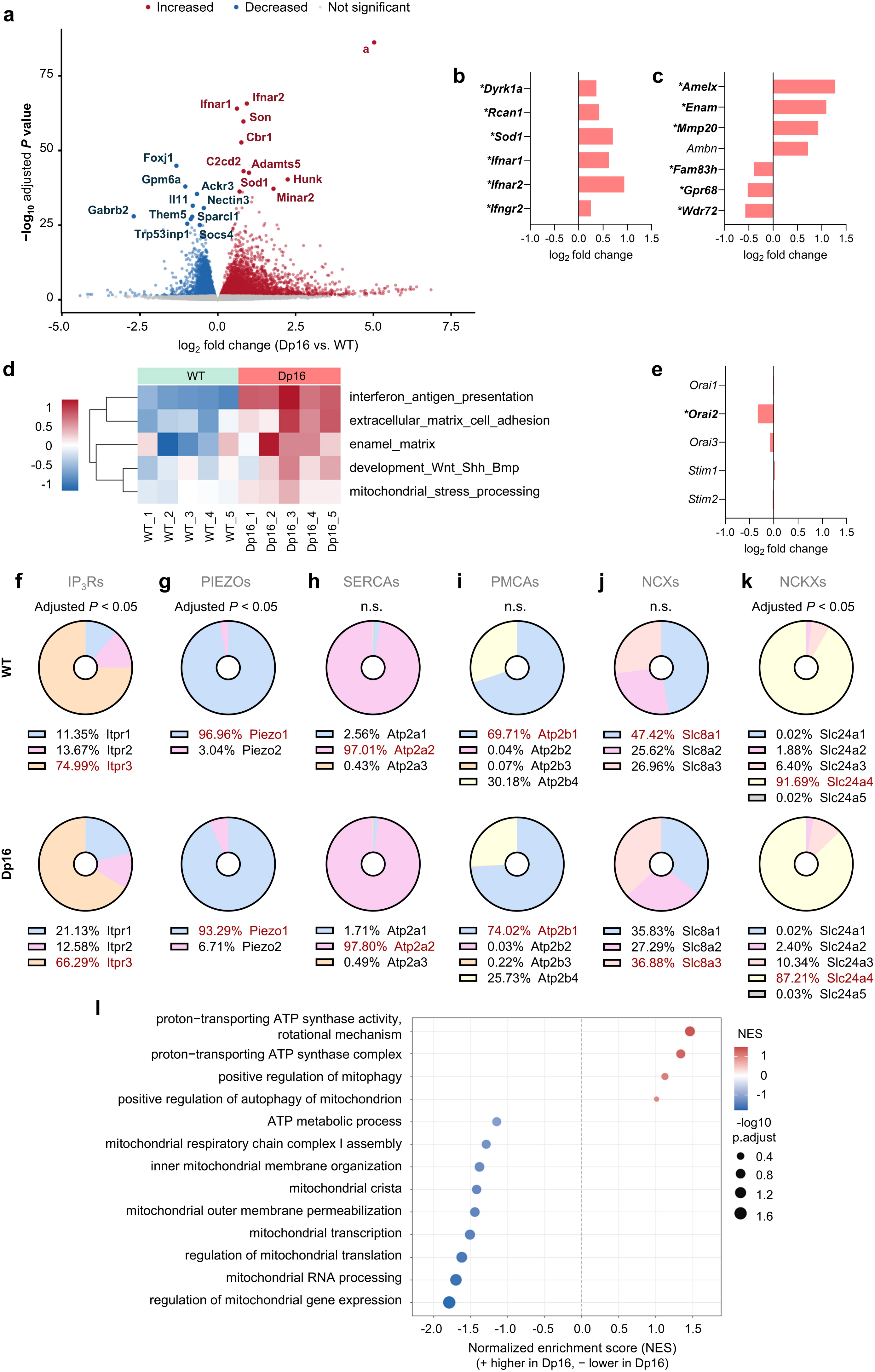
RNA sequencing of Dp16 and WT ameloblasts. **a** Volcano plot showing differentially expressed genes. We identified 5,874 genes were differentially expressed. Red and blue dots indicate significantly upregulated (*n* = 2,933) and downregulated (*n* = 2,941) genes, respectively. Gray dots represent genes that are not significantly altered. Differentially expressed genes were identified based on an adjusted Benjamini-Hochberg *P* value < 0.01. The top 10 significantly upregulated and downregulated genes are labeled. **b, c** Log_2_ fold changes in the expression of selected Hsa21 orthologs triplicated in Dp16 ameloblasts (**b**), enamel formation-related genes (**c**) in Dp16 relative to WT ameloblasts. Asterisks (*) indicate statistically significant differential expression (adjusted *P* < 0.01). **d** Heatmap showing the relative expression of selected gene modules in WT and Dp16 ameloblasts. Each cell represents the mean gene-expression z-score of the selected genes within a module for an individual sample. Red and blue indicate relatively higher and lower expression, respectively. **e** Log_2_ fold changes in the expression of store-operated Ca^2+^ entry (SOCE)-related genes in Dp16 relative to WT ameloblasts. Asterisks (*) indicate statistically significant differential expression (adjusted *P* < 0.01). **f-k** Relative transcript abundance of genes involved in intracellular Ca^2+^ signaling and homeostasis in WT and Dp16 ameloblasts, including inositol 1,4,5-trisphosphate receptors (IP_3_Rs; **f**), PIEZO channels (**g**), sarco/endoplasmic reticulum Ca^2+^-ATPases (SERCAs; **h**), plasma membrane Ca^2+^-ATPases (PMCAs; **i**), Na^+^/Ca^2+^ exchangers (NCXs; **j**), and Na^+^/Ca^2+^-K^+^ exchangers (NCKXs; **k**). Relative transcript abundance within each gene family was calculated using gene-level transcripts per million (TPM) values. Pie charts represent the mean percentages with the most abundant gene within each family highlighted in red. Differences in relative transcript composition between WT and Dp16 ameloblasts were assessed using permutational multivariate analysis of variance (PERMANOVA) based on Bray-Curtis dissimilarities, followed by Benjamini-Hochberg correction across the six gene families. Adjusted *P* < 0.01 was considered statistically significant; n.s. = not significant. *n* = 5 per group. **l** Gene set enrichment analysis (GSEA) of mitochondrial function-related pathways in Dp16 ameloblasts. Positive and negative normalized enrichment scores (NES) indicate enrichment in Dp16 relative to WT ameloblasts, respectively. Dot color represents the NES, and dot size represents -log_10_ (adjusted *P* value).

Pathway analysis also identified enrichment of genes associated with active interferon signaling (Fig. 3d), in alignment with previous reports documenting widespread interferon hyperactivity across multiple tissues in Dp16^47–49^. We also observed enrichment of genes involved in early stages of tooth development, including members of the *Wnt*, *Shh*, and *Bmp* signaling families (Fig. 3d). These pathways participate in the development of the enamel knot, a transient signaling center involved in tooth development and patterning that forms before the expression and secretion of the enamel matrix proteins^50^ analyzed in Fig. 3c.

Because SOCE was decreased in Dp16 ameloblasts, we examined the expression of genes encoding the components of SOCE. The expression levels of *Stim1*, *Stim2*, *Orai1*, and *Orai3* were not significantly reduced in Dp16 ameloblasts (Fig. 3e). In contrast, *Orai2*, which we previously found to be upregulated in other Dp16 tissues ^38^, was downregulated in Dp16 ameloblasts, highlighting the tissue-specific nature of gene expression changes in DS. We further examined genes involved in Ca^2+^ handling in ameloblasts. In the case of the IP_3_R, PIEZO, and NCKX gene families there was a significant shift in the relative transcript composition between WT and Dp16 cells. In the IP_3_R family the relative abundance of *Itpr1* increased in Dp16, whereas *Itpr3* decreased. There was a significant increase in the abundance of *Piezo2* in Dp16 ameloblasts compared to WT, although *Piezo1* remained the dominant isoform in these cells as shown previously^51^. Within the NCKX gene family, isoform composition shifted towards increased *Atp2b3* expression in Dp16. No significant compositional differences were detected in the SERCA, PMCA, or NCX families (Figs. 3 f–k and Table S1), although expression several individual Ca^2+^-handling genes was increased relative to WT, including *Slc8a1*, *Slc8a2*, *Slc24a2*, and *Slc24a3* (Fig. S5).

Because mitochondrial dysfunction is a frequently reported feature of DS and our pathway analysis indicated an increase in mitochondrial stress processing (Fig 3d), we further examined mitochondrial-associated pathways using gene set enrichment analysis (GSEA) of differentially expressed genes. This analysis revealed an overall downregulation of multiple mitochondrial processes, including those involved in mitochondrial gene expression, cristae organization, and the expression and assembly of electron transport complexes (Figs. 3l, S6, and S7). A notable exception was upregulation of pathways related to the electron transport complex V, possibly driven by the presence of the *Atp5po* and *Atp5pf* genes on human chromosome 21 and thus reflects an increase in gene dosage. We also documented a decrease in the expression of several genes encoding subunits of the MCU complex (Fig S6a) ^52^, and several genes involved in the control of mitochondrial dynamics were likewise reduced including the fission proteins *Dnm1l* and *Mff* (Fig. S6b).

## Discussion

Individuals with DS exhibit several developmental dental abnormalities, including microdontia, malformed teeth, hypodontia, and delayed tooth eruption^53^. Enamel defects are also frequently reported and include enamel hypoplasia, characterized by reduced enamel thickness, and hypomineralization or hypocalcification, characterized by reduced mineral content and altered enamel structure^10,11,54^. Compared to children without DS, children with DS have a greater prevalence of dental development defects ^10^. Enamel in DS is less mineralized than in euploid individuals with DS enamel showing altered Ca/P ratios^11^. In mandibular second primary molars and first permanent molars the enamel height is reduced in DS teeth with thinner enamel (i.e. enamel hypoplasia)^54^. Clinically, DS enamel shows increased solubility to acid etching relative to controls indicating that DS primary molars need reduced etching time when prepared for pit and fissure sealants or composites for restorations^12^. These observations suggest that enamel formation and mineralization may be disrupted in DS. However, the underlying molecular and cellular mechanisms remain poorly understood. In the present study, we investigated enamel abnormalities in Dp16 mice.

The incisor enamel of Dp16 mice exhibited several abnormalities consistent with those observed in humans with DS. Mouse enamel, like human enamel, is characterized by rod–interrod patterns that reflect the organization of enamel matrix secretion by ameloblasts. During the secretory stage, ameloblasts maintain a cellular extension at their distal pole, known as Tomes’ process, which helps determine the sites of matrix secretion and contributes to enamel rod formation ^17,20^. Alterations in rod–interrod patterns may therefore reflect changes in ameloblast organization or Tomes’ process function. We observed apparently normal rod–interrod patterns in Dp16 enamel by SEM. However, BSE-SEM analysis, which provides a relative indication of mineralization, indicated a modest reduction in enamel mineralization, which occurs in the maturation stage. Micro-CT analysis showed no obvious impairment of tooth eruption in Dp16 mice, whereas SEM measurements revealed shorter incisor crowns in age-matched Dp16 mice compared to WT. This finding is consistent with increased incisor wear, although longitudinal measurements would be required to establish an increased rate of wear directly.

Mature or fully mineralized enamel is approximately 96% mineral content by weight^20^. Its principal mineral phase is hydroxyapatite, Ca_10_(PO_4_)_6_(OH)_2_, in which Ca^2+^ is the dominant cation^20^. To assess changes in enamel composition in Dp16 mice, we measured elemental calcium by energy-dispersive X-ray spectroscopy (EDX), which identifies elements by detecting characteristic X-rays emitted when a focused electron beam interacts with the sample. EDX revealed an approximately 10% reduction in elemental calcium in Dp16 enamel, consistent with the BSE-SEM findings. Previous studies have reported positive relationships between enamel mineral content, including calcium and phosphate concentrations, and mechanical properties such as hardness and elastic modulus ^55,56^. Hardness describes the resistance of a material to localized indentation, whereas the elastic modulus (Young’s modulus) describes its stiffness, or resistance to elastic deformation. Reduced values for these properties indicate diminished resistance to indentation and elastic deformation under mechanical loading^57^. Consistent with its lower calcium content, Dp16 enamel exhibited reduced hardness and elastic modulus, indicating impaired mechanical properties.

To investigate the cellular basis of the reduced enamel calcium content in Dp16 mouse enamel, we examined SOCE and mitochondrial Ca^2+^ responses in ameloblasts. We observed an approximately 30% reduction in SOCE peak in Dp16 ameloblasts compared with the WT cells. This reduction is similar to the decrease in SOCE that we previously reported in salivary acinar cells from Dp16 mice ^38^. However, when applying ATP stimulation, a potent physiological trigger of SOCE in ameloblasts ^39^, we observed a 50% reduction in SOCE peak. Thus, receptor-mediated ER Ca^2+^ release revealed a more pronounced difference than passive store depletion with the SERCA inhibitor, CPA. This pattern differed from that observed in Dp16 salivary acinar cells, in which the reduction in SOCE following carbachol stimulation was less pronounced^38^. Nevertheless, both experimental approaches demonstrated deficient SOCE in Dp16 ameloblasts. The importance of SOCE for enamel mineralization is supported by studies showing that deletion of *Stim1* and *Stim2* in epithelial cells, including ameloblasts, nearly abolishes SOCE and results in substantial enamel hypomineralization^21^. In humans, mutations in *STIM1* or *ORAI1* can also severely impair enamel mineralization^58^. It is intriguing that, with the exception of *Orai2* transcript levels, none of the other SOCE-associated genes were decreased despite a reduction in SOCE. This may suggest that other mechanism may be affecting SOCE. It has been reported that post-translational modifications in STIM1 or ORAI1 can alter protein function affecting SOCE^59^, and redox changes can affect STIM1^60^, or even changes in the stoichiometry of STIM1 and ORAI1 can affect SOCE by influencing their coupling efficiency^61^. Other Ca²⁺-associated genes differentially expressed in Dp16 mice include, *Itpr1*, *Piezo2*, *Atp2b3*, *Slc8a1*, *Slc8a2*, *Slc24a2*, *Slc24a3*, and *Itpr3* which encode proteins for Ip_3_R, Na^+^/Ca^2+^ exchangers and Ca^2+^ pumps, expressed in ameloblasts^41,62–64^. Although these changes suggest altered Ca²⁺ homeostasis in Dp16 ameloblasts, to date, mutations in these genes have not been linked to abnormal enamel phenotypes in humans or mice. Given the importance of SOCE during enamel mineralization, the reduced SOCE activity we’ve observed in DP16 ameloblasts is likely a contributing factor to enamel hypomineralization in these animals.

SOCE and mitochondrial Ca^2+^ handling are functionally interconnected: Ca^2+^ entry through ORAI1 channels can promote mitochondrial Ca^2+^ uptake, while mitochondria can help sustain SOCE ^65,66^. Our findings reveal an association between impaired SOCE and altered mitochondrial Ca^2+^ handling in Dp16 ameloblasts. In addition to reduced cytosolic Ca^2+^ responses, Dp16 cells showed smaller mitochondrial Ca^2+^ signals following ATP stimulation and a reduced FCCP-evoked cytosolic calcium response. These observations are consistent with reduced mitochondrial Ca^2+^ accumulation. This is also supported by a reduction in transcript levels of genes forming and regulating the MCU complex (Fig. S6) including *Mcu*, and three modulators of the uniporter, *Mcub, Mcur1,* and *Micu*^67–70^. Furthermore, *Slc8b1*, which encodes for the mitochondrial exchanger NCLX which transfers Ca^2+^ out of the matrix, was upregulated in the Dp16^71^. Together these data suggest that Dp16 ameloblasts have alterations in mitochondrial Ca^2+^ dynamics, although the present findings do not establish whether reduced SOCE is the primary cause of the mitochondrial changes or *vice versa*.

Transcriptomic analysis revealed broad downregulation of genes and pathways associated with mitochondrial function, including mitochondrial gene expression and ATP metabolic processes. This pattern is consistent with our previous findings in Dp16 salivary glands, where ATP levels were also reduced ^38^. These results implicate mitochondrial dysregulation in Dp16 ameloblasts. During enamel formation, mitochondrial abundance, oxidative phosphorylation, ATP production, reactive oxygen species (ROS), and thiol oxidation—including post-translational modifications such as S-glutathionylation—increase during the maturation stage^28^. It is therefore plausible that the downregulation of mitochondrial-associated processes observed in Dp16 ameloblasts could affect some of these functions. Nevertheless, the enamel phenotype in Dp16 mice appears less severe than that reported in mouse models with loss of mitochondrial DNA, in which enamel defects are pronounced^72^.

Transcriptomic analysis also provided insights into alterations in the expression of enamel matrix genes and pathways associated with tooth formation. In agreement with similar findings across multiple tissues^47–49^, we observed upregulation of genes in the interferon (IFN) pathway. Notably, the interferon gamma receptor encoded on chromosome 21 (IFNGR2), which we observed to be overexpressed in the enamel of Dp16, was found to be highly expressed in multiple cell types of the enamel organ and proposed to be involved in enamel formation^73^. Furthermore, elevation of IFN/JAK/STAT signaling could contribute to enamel defects, as observed in patients with gain-of-function mutations in STAT1^74^. JAK/STAT signaling plays a critical role in many dento-maxillofacial abnormalities^75^. Pathway analysis also revealed an enrichment of “extracellular matrix” and “development of *Wnt*, *Shh* and *Bmp*” pathways. Although altered signaling through these pathways has been reported in DS ^76–78^, the present data do not establish that their enrichment in Dp16 ameloblasts is a direct consequence of those previously described changes.

An enrichment of extracellular matrix pathways is likely linked to increased *Amelx* (amelogenin), *Ambn* (ameloblastin), *Enam* (enamelin) and *Mmp20* (matrix-tetalloprotease-20) transcripts, all essential genes in enamel development^13^. Elevated amelogenin expression in Dp16 mice, a hyperabundant protein in the enamel matrix^13,79^, may contribute to the altered enamel phenotype in Dp16 mice. Transgenic mouse studies have shown that increased amelogenin expression, depending on the isoform and gene dosage, can result in reduced enamel thickness, abnormal mineral density, and altered enamel microstructure^80–82^. However, transcript levels for *Amelx* may not necessarily translate into an abundance of the protein as AMELX is immediately cleaved by proteases into several smaller products^83^.

The present study characterizes enamel abnormalities and associated molecular changes in Dp16 mice. The enamel phenotype includes features that resemble those reported in individuals with DS, particularly reduced mineralization. The reduced calcium content and impaired mechanical properties observed in Dp16 enamel may contribute to increased susceptibility to wear. Our previous finding that DS-derived induced pluripotent stem cells also exhibit reduced SOCE^38^ further supports the possibility that altered Ca^2+^ signaling may be relevant to enamel abnormalities in DS. We previously proposed that increased ORAI2 expression could contribute to SOCE deficiency in several Dp16 tissues, because ORAI2 overexpression can negatively regulate SOCE in a human salivary gland cell line^38^. However, *Orai2* expression was reduced, rather than increased, in Dp16 ameloblasts, indicating that the mechanism underlying SOCE deficiency may differ among tissues. Alternatively, SOCE impairment may be associated with broader changes in mitochondrial function, as suggested by the reduced mitochondrial Ca^2+^ responses and downregulated mitochondrial pathways observed here. Further studies will be required to determine the causal relationships among altered SOCE, mitochondrial function, enamel matrix regulation, and enamel mineralization in DS.

In summary, this study investigates the molecular and cellular mechanisms underlying enamel abnormalities in Down syndrome (DS), using the Dp16 mouse model. The findings indicate that Dp16 mice develop enamel with reduced mineral content and altered mechanical properties, accompanied by changes in Ca^2+^ signaling in enamel-organ cells. In particular, reduced SOCE, together with alterations in mitochondrial function and Ca^2+^ handling, suggests that impaired Ca^2+^ homeostasis may contribute to the enamel phenotype. Transcriptomic analyses further reveal changes in genes and pathways associated with mitochondrial function and enamel development, including genes encoding enamel matrix proteins. The enrichment in enamel matrix proteins characteristic of the secretory stage together with decreased mitochondrial pathways that are more relevant during maturation, lead us to speculate that Dp16 ameloblast may experience a developmental delay in mineralization. Combined, out work provide evidence that trisomy 21-associated changes in cellular Ca^2+^ signaling and mitochondrial function may disrupt enamel formation and mineralization. Overall, this study identifies potential molecular mechanisms contributing to enamel defects in DS and provides a foundation for further investigation of how altered ameloblast function affects dental health in individuals with DS.

## Acknowledgements

This work was funded by the National Institute of Dental and Craniofacial Research (NIDCR) and INCLUDE (INvestigation of Co-occurring conditions across the Lifespan to Understand Down syndrome) R01 grants to R.S.L. and B.R. (DE027679, DE032846). R.S.L. was also supported by NYU MA003 funds. J.M.E. was funded by NIH grant R24OD035579 (NIH Office of the Director), Global Down Syndrome Foundation, and the Anna and John J. Sie Foundation. Y.I. was supported by AD105 grant. S.H. was supported by RO1-DE031946 from NIDCR.

## Methods and Materials

### Mice

Wild-type (WT; C57BL/6J, Stock No. 000664) mice and Dp16 mice [*B6.129S7-Dp(16Lipi-Zbtb21)1Yey/J*, Stock No. 013530], a mouse model of Down syndrome, were obtained from the Jackson Laboratory. Mice were housed under specific pathogen-free (SPF) conditions at the NYU College of Dentistry animal facility and maintained on a 12-h light/dark cycle at a controlled temperature of 22 ± 2 °C and a relative humidity of 60 ± 10 %. Standard chow and water were provided *ad libitum*. All animal procedures were performed in accordance with the protocol approved by the Institutional Animal Care and Use Committee (IACUC) of NYU (Protocol No. IA16-00625).

### Microcomputed tomography (micro-CT) and incisor crown measurements

Mandibles were dissected from WT and Dp16 mice and cleaned of surrounding soft tissues. Samples were scanned using a SkyScan micro-CT system (SkyScan 1172, Kontich, Belgium). Images were acquired using a 10 MP digital detector, 10 W energy (100 kV and 100 mA), and a 0.5 mm aluminum filter with a 9.7 μm image voxel size micro-CT 40 scanner (Scanco Medical) at an X-ray tube voltage of 70 kV and a slice resolution of 13 µm. The acquired data were exported in DICOM format and imported into Amira 6.1.1 software for image processing. Semiautomatic segmentation was performed to distinguish enamel from dentin and generate three-dimensional (3D) surface models as described^21^. Incisor crown height was measured in a lateral view, with the mesial face perpendicular to the observer, the lengths of the lingual and distal faces were measured between the bone edge and the beginning of the wear facet using ImageJ.

### Scanning electron microscopy (SEM)

Mandibles from WT and Dp16 mice were dissected, cleaned of soft tissues, and dehydrated through a graded ethanol series to 100 % ethanol at 4 °C. Hemimandibles were embedded in polymethyl methacrylate (PMMA) resin, sectioned using a circular diamond saw, and polished to a 1-µm surface finish, as previously described^21^. To examine enamel microstructure, samples were etched with 37 % phosphoric acid for 5 s, rinsed with deionized water, coated with iridium, and imaged in secondary electron mode. To assess differences in enamel mineralization, backscattered electron (BSE) imaging was performed using a Zeiss EVO-50 variable-pressure scanning electron microscope without conductive coating at a chamber pressure of 50 Pa, an accelerating voltage of 15 kV, and a beam current of 200 pA. WT and Dp16 samples were analyzed in parallel using identical brightness and contrast settings established for WT samples. Grey-level images were subject to an 8-bit color look-up table for visual comparison of differences in mineralization density between samples as described^84^.

### Primary enamel organ (EO) cell culture

Primary EO cells were isolated from the mandibular incisors of WT and Dp16 mice to culture ameloblasts, as previously described^21,62^. Briefly, isolated EO cells were enzymatically digested with Liberase (0.25 mg/mL; Roche) for 30 min at 37 °C, washed with Hanks’ balanced salt solution (HBSS), and plated onto 25 mm optical borosilicate Cell-Tak-coated coverslips (Corning). Cells were maintained in X-VIVO 15 medium (Lonza) supplemented with 10 % fetal bovine serum (FBS), 1 % penicillin/streptomycin, and 1 % glutamine. All experiments were performed within 24 h of cell isolation.

### Intracellular Ca^2+^ imaging

Primary EO cells isolated from WT and Dp16 mice were loaded with 1 µM Fura-2 AM (Cat. No. F1221, Invitrogen) for 1 h, 2 µM Fluo-4 AM for 20 min, or 2 µM Rhod-2 AM (Cat. No. R1245MP, Invitrogen) for 20 min at room temperature. The normal Ringer’s solution contained (in mM) 155 NaCl, 4.5 KCl, 2.5 CaCl_2_, 1 MgCl_2_, 10 D-glucose, and 10 HEPES (pH 7.4, adjusted with NaOH; Sigma). In nominally Ca^2+^-free Ringer’s solution, CaCl_2_ was omitted and the MgCl_2_ concentration was increased to 3.5 mM to maintain osmolarity. During Ca^2+^ measurements, cells were continuously perfused with Ringer’s solution at a flow rate of 5-6 mL/min using a VC-8 valve controller (Harvard Bioscience). Fluorescence images were acquired at 5-s intervals using a Nikon Eclipse Ti2-E inverted microscope equipped with a Nikon S Fluor 20x objective (NA 0.75) and a DS-Qi2 camera, controlled by NIS Elements software (version 5.20.01, Nikon). For Fura-2 AM-loaded cells, fluorescence was recorded by alternating excitation at 340 and 380 nm and collecting emission at 510 nm. Cytosolic Ca^2+^ levels were assessed by calculating the fluorescence ratio (F_340_/F_380_). For Fluo-4 AM (F_488_)- and Rhod-2 AM (F_555_)-loaded cells, background-corrected fluorescence intensities were measured in individual regions of interest (ROIs) and normalized to baseline fluorescence. All fluorescence analyses were performed using ImageJ (version 1.53j). To assess store-operated Ca^2+^ entry (SOCE), endoplasmic reticulum (ER) Ca^2+^ stores were depleted by treatment with 20 µM cyclopiazonic acid (CPA; Cat. No. 1530, Sigma) or 100 µM ATP in Ca^2+^-free Ringer’s solution, followed by the readdition of 2.5 mM extracellular Ca^2+^. Where indicated, cells were treated with 1 µM Synta66 to inhibit SOCE. SOCE was quantified by measuring the peak amplitude and initial rate of Ca^2+^ entry. ATP-induced changes in cytosolic and mitochondrial Ca^2+^ levels were measured using Fluo-4 AM and Rhod-2 AM, respectively, in the presence of 2.5 mM extracellular Ca^2+^. To assess changes in cytosolic Ca^2+^ levels following mitochondrial depolarization, Fluo-4 AM-loaded cells were treated with 10 µM carbonyl cyanide p-trifluoromethoxyphenylhydrazone (FCCP).

### Mitochondrial membrane potential measurements

Mitochondrial membrane potential (ΔΨm) was assessed using tetramethylrhodamine methyl ester (TMRM), a cell-permeant fluorescent dye that accumulates in mitochondria in a membrane potential-dependent manner, as previously described (PMID: 35084775). Briefly, primary EO cells isolated from WT and Dp16 mice were loaded with 40 nM TMRM in the presence of 1 μM cyclosporine H for 30 min at 37 °C. Mitochondrial depolarization was induced by treatment with 10 μM FCCP in the presence of 2.5 mM extracellular Ca^2+^. Fluorescence images were acquired using the same imaging system described above for intracellular Ca^2+^ measurements. Changes in TMRM fluorescence (F_555_) intensity were monitored over time to assess mitochondrial membrane potential.

### RNA isolation

Total RNA was isolated using the miRNeasy Mini Kit (Cat. No. 1038703, Qiagen) according to the manufacturer’s instructions for subsequent RNA sequencing. RNA purity was assessed by measuring the A_260_/A_280_ ratio using a NanoDrop spectrophotometer (Cat. No. 13400519, Thermo Scientific).

### RNA Sequencing and data analysis

Quality control of 1,367,332,620 raw paired-end reads (119,994,336 to 156,150,203 per sample), sequenced on an Illumina platform, was performed using FastQC (v0.11.5). Low-quality reads, sequencing adapters, and overrepresented k-mers were removed using Trimmomatic (v0.32), resulting in a total of 1,250,612,535 trimmed reads (109,471,196 to 145,086,051 per sample). The trimmed reads were aligned using the STAR aligner (v2.5.2a) with default parameters to the *Mus musculus* reference genome (Ensembl release Mus_musculus.GRCm38.95) to produce BAM files. Raw read counts per gene were generated using HTSeq-count (v0.6.1p1) with default parameters using the GRCm38.95 GTF and stranded library settings. Genes with ≥5 reads in at least three of five samples in either group were retained. Differential expression was assessed using DESeq2 (v1.50.2) with size-factor normalization and Wald tests. Genes with Benjamini–Hochberg (BH)-adjusted P < 0.01 were considered differentially expressed. PCA was performed on variance-stabilized counts. For module analysis, variance-stabilized expression values were standardized to gene-wise z-scores across all ten samples and averaged within each sample for five manually curated gene modules. Heatmaps were generated using pheatmap (v1.0.13), with hierarchical clustering of modules and samples ordered by condition. Gene-set analyses used mouse Gene Ontology annotations from org.Mm.eg.db (v3.22.0), with genes ranked by signed DESeq2 Wald statistics. Competitive enrichment was assessed using limma’s cameraPR (v3.66.0), and mitochondrial-focused GSEA was performed using fgsea (v1.36.2), testing gene sets containing 10–500 eligible genes. Enrichment significance was defined as BH-adjusted P < 0.05, with correction across the gene sets tested in each analysis. Raw and processed RNA-sequencing data will be deposited in the Gene Expression Omnibus (GEO) and made publicly available upon publication.

### Relative transcript abundance and compositional analysis

Transcript-level TPM values were obtained using Salmon (v0.10.2). Gene-level TPM values were calculated by summing the TPM values of all transcripts assigned to each gene using Ensembl transcript-to-gene annotations (GRCm38, release 95). For each sample, the relative transcript abundance of each gene was calculated as a percentage of the total TPM within its respective gene family. The mean percentages were calculated for each experimental group. Differences in relative transcript composition between WT and Dp16 ameloblasts were assessed for each gene family using permutational multivariate analysis of variance (PERMANOVA) based on Bray-Curtis dissimilarities. Exact *P* values were calculated using all 252 possible group assignments. Homogeneity of multivariate dispersion was assessed using PERMDISP with spatial medians, small-sample bias adjustment, and 9,999 permutations requested. *P* values for PERMANOVA and PERMDISP were separately adjusted across the six gene families using the Benjamini-Hochberg method. An adjusted *P* value < 0.05 was considered statistically significant. Statistical analyses were performed using R (v4.6.2) with the vegan (v2.7-8) and permute (v0.10-1) packages.

### Data analyses and statistics

Statistical analyses, excluding RNA-seq and proteomics data analyses, were performed using GraphPad Prism 9 (GraphPad Software Inc.). Data are presented as mean ± standard error of the mean (SEM). Statistical comparisons between groups were performed using two-tailed unpaired Student’s *t*-tests or one-way analysis of variance (ANOVA) followed by Tukey’s multiple comparisons test, as indicated in the figure legends. Differences were considered statistically significant at *P* < 0.05: * *P* < 0.05, ** *P* < 0.01, *** *P* < 0.001, and **** *P* < 0.0001. n.s. = not significant.

