## Supplementary material for "Molecular and Phenotypic Deficits in Down Syndrome Enamel": Suplementary tables and Figures

[c] UMR 7206 Ecoanthropologie, MNHN-CNRS-UParisCité, U*niversité Paris Cité, INSERM U1333 Santé Orale, et Plateforme Imagerie du Vivant (PIV), FHU-DDS-net, Dental School, Montrouge, France*

[d] *Department of Neuroscience and Physiology, NYU Grossman School of Medicine, New York*

[e] *Linda Crnic Institute for Down Syndrome, University of Colorado Anschutz, 12700 East 19th Avenue, Aurora, CO 80045, USA.*

[f] *Department of Preventive and Restorative Dental Sciences, University of California, San Francisco, San Francisco, California;*

[g] *Department of Internal Medicine, Division of Cardiology, University of Texas Southwestern Medical Center, 5323 Harry Hines Blvd, Dallas, TX 75390, USA*

(*) both authors contributed equally to this work

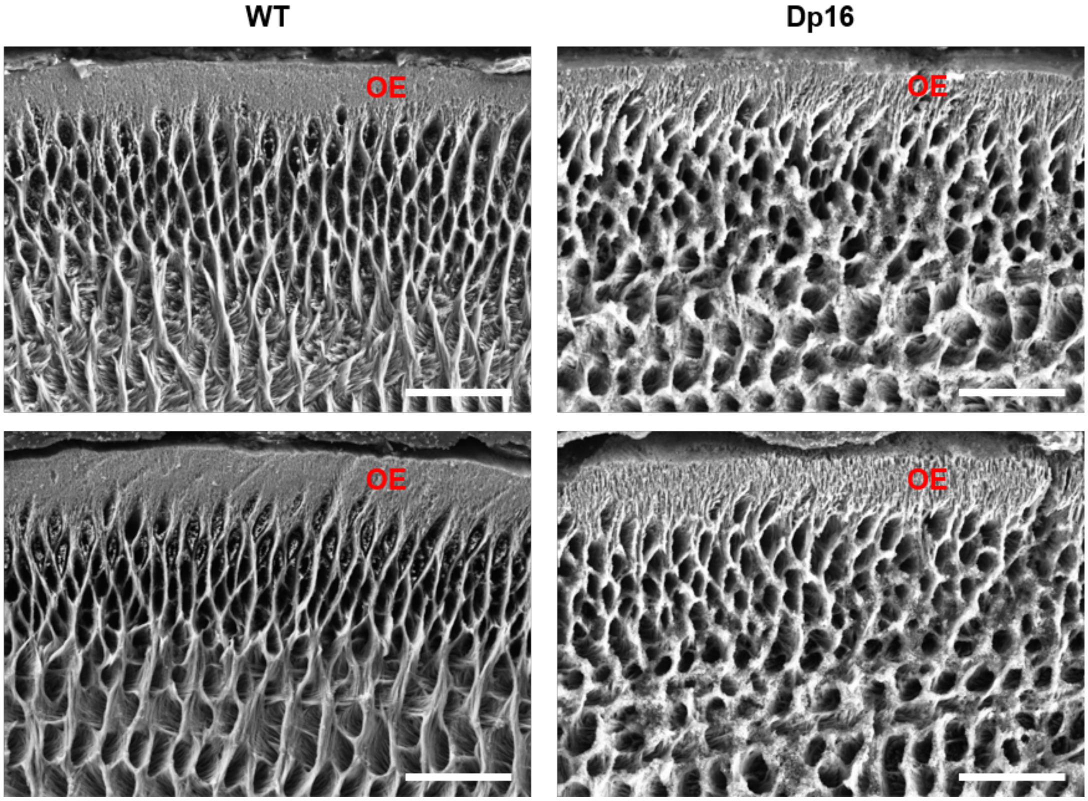


**Fig. S1** Representative secondary electron SEM micrographs of the incisor enamel microstructure in WT and Dp16 mice. Scale bars = 10 μm. OE, outermost enamel layer.

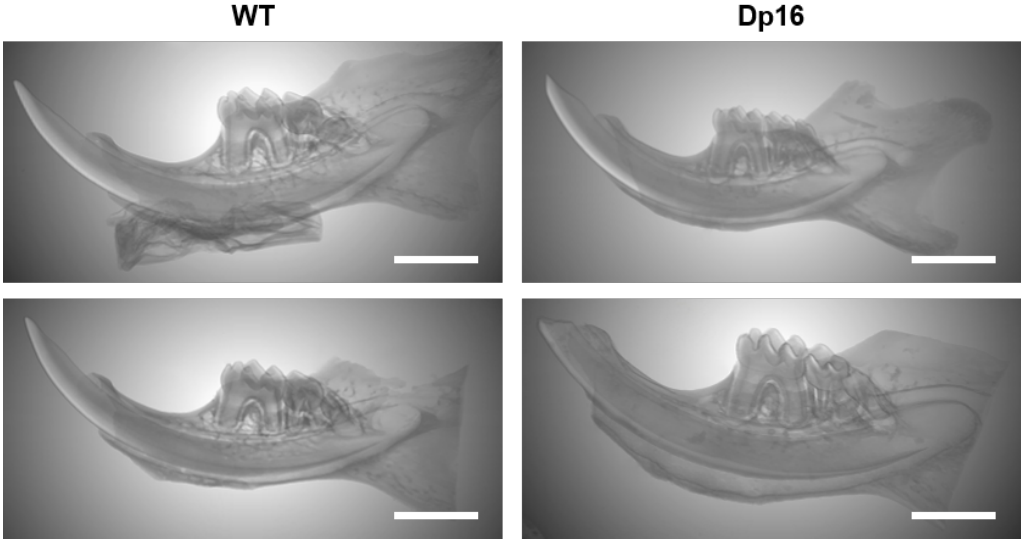


**Fig S2.** Micro-CT images of the lower jaw of WT and Dp16 mice. Scale bars = 10 μm. OE, outermost enamel layer.

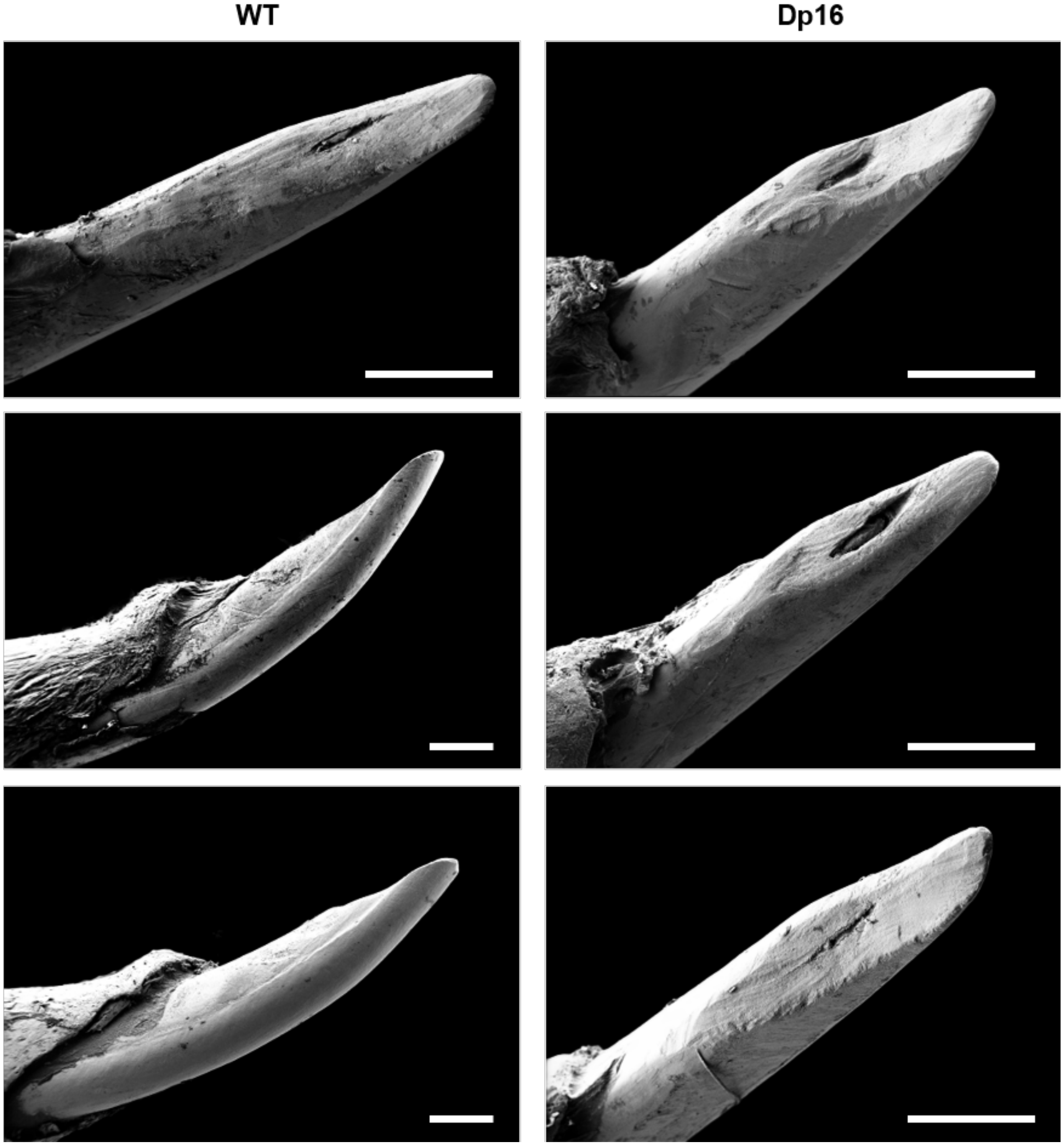


**Fig. S3** Representative SEM micrographs of mandibular incisors from WT and Dp16 mice. Scale bars = 500 μm.

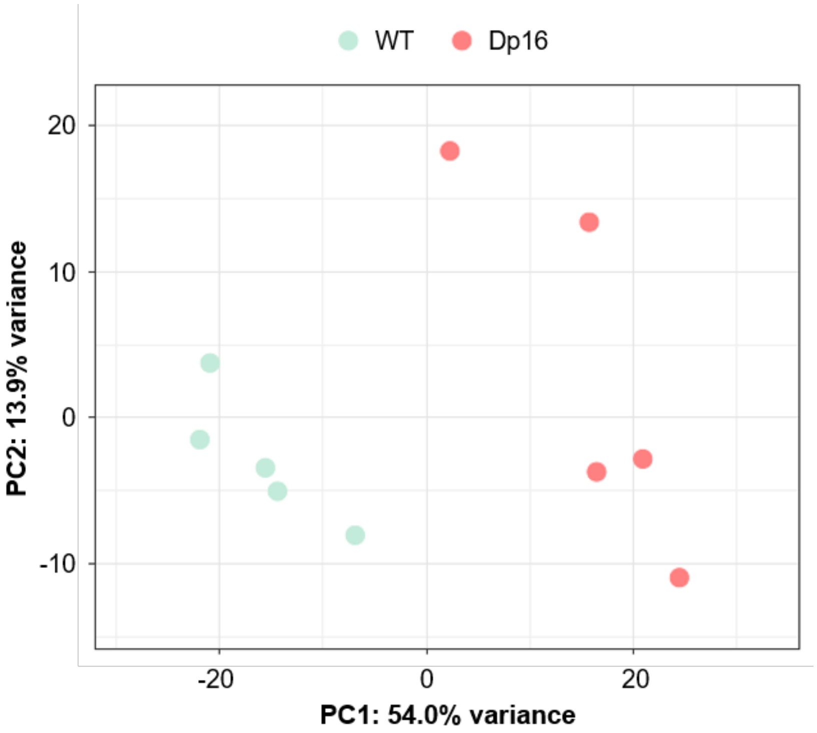


**Fig. S4** Principal component analysis (PCA) of RNA sequencing-derived transcriptomic profiles in WT and Dp16 ameloblasts. Each dot represents an individual sample. $n = 5$ per group.

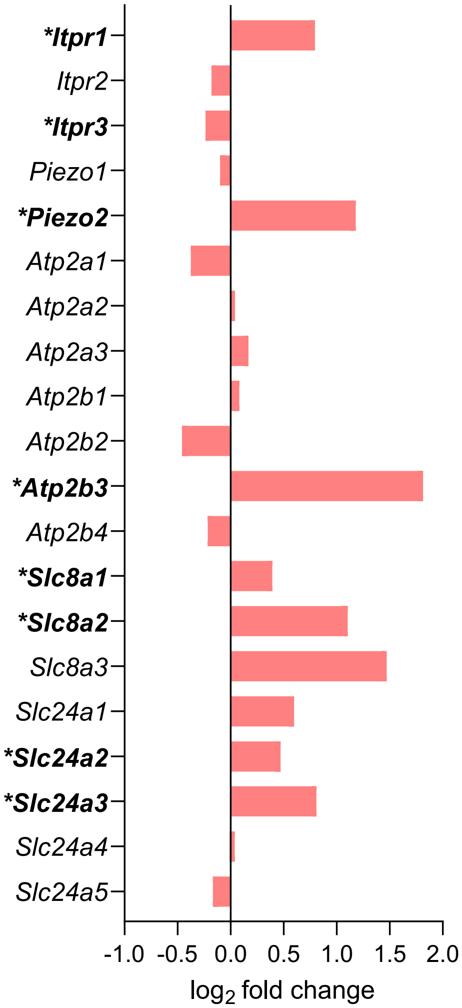


**Fig. S5** $Log_2$ fold changes in the expression of genes involved in intracellular $Ca^{2+}$ homeostasis in Dp16 relative to WT ameloblasts. Asterisks (*) indicate statistically significant differential expression (adjusted $P < 0.01$). $n = 5$ per group.

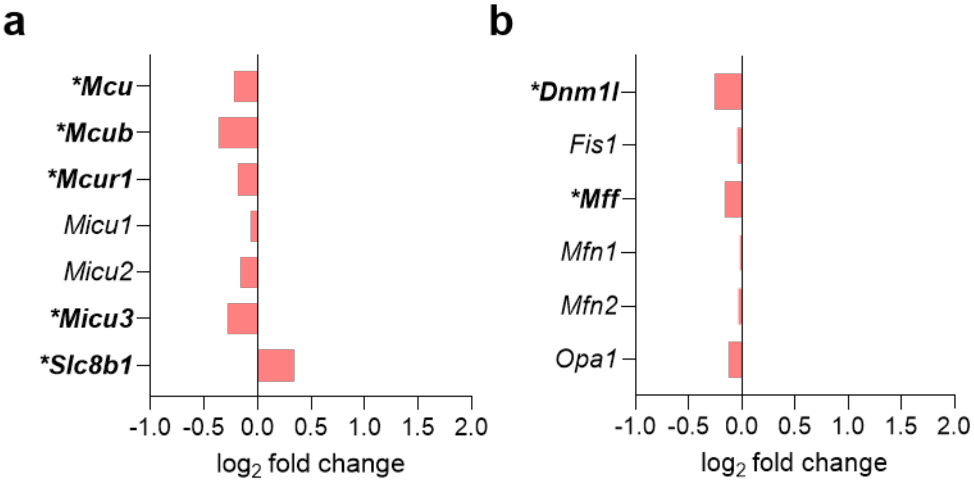


**Fig. S6** $Log_2$ fold changes in the expression of genes associated with mitochondrial $Ca^{2+}$ homeostasis (**a**) and dynamics (**b**) in Dp16 relative to WT ameloblasts. Asterisks (*) indicate statistically significant differential expression (adjusted $P < 0.01$). $n = 5$ per group.

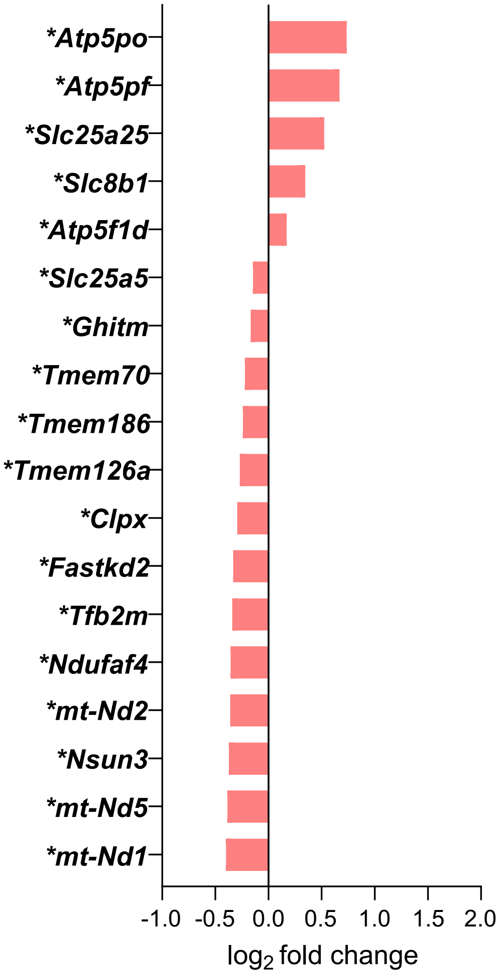



**Fig. S7** $Log_2$ fold changes in the expression of selected genes associated with mitochondrial function in Dp16 relative to WT ameloblasts Asterisks (*) indicate statistically significant differential expression (adjusted $P < 0.01$). $n = 5$ per group.

| Gene family | Pseudo-$F$ | $R^2$ | Exact $P$ | Adjusted $P$ | PERMDISP $F$ | PERMDISP $P$ | PERMDISP adjusted $P$ |
| --- | --- | --- | --- | --- | --- | --- | --- |
| $IP_3R$ | 16.810 | 0.678 | 0.0079 | **0.0476** | 1.137 | 0.3023 | 0.4535 |
| PIEZO | 8.386 | 0.512 | 0.0159 | **0.0476** | 5.618 | 0.0311 | 0.0933 |
| SERCA | 1.998 | 0.200 | 0.1667 | 0.1825 | 0.622 | 0.4601 | 0.4601 |
| PMCA | 3.810 | 0.323 | 0.1190 | 0.1786 | 8.542 | 0.0088 | 0.0528 |
| NCX | 1.909 | 0.193 | 0.1825 | 0.1825 | 0.619 | 0.4382 | 0.4601 |
| NCKX | 9.140 | 0.533 | 0.0238 | **0.0476** | 1.157 | 0.2918 | 0.4535 |

**Table S1** Statistical analysis of relative transcript composition within $Ca^{2+}$ signaling-related gene families in WT and Dp16 ameloblasts. Differences in relative transcript composition were assessed using permutational multivariate analysis of variance (PERMANOVA) based on Bray-Curtis dissimilarities. Homogeneity of multivariate dispersion was assessed using permutational analysis of multivariate dispersions (PERMDISP). Benjamini-Hochberg (BH) correction was applied separately to PERMANOVA and PERMDISP across the six gene families. Statistically significant adjusted $P$ values ($< 0.05$) are indicated in bold. $n = 5$ mice per group.

Pseudo-$F$: ratio of between-group to within-group mean squares; $R^2$: proportion of distance-based variation explained by genotype; Exact $P$: PERMANOVA $P$ value calculated using all 252 possible group assignments; Adjusted $P$: BH-adjusted PERMANOVA $P$ value; PERMDISP $F$: test statistic for multivariate dispersion; PERMDISP $P$: unadjusted $P$ value for PERMDISP; PERMDISP adjusted $P$: BH-adjusted PERMDISP $P$ value.
